# Infection persistence, caste turnover, and host density shape divergent parasite seasonality in an invasive bumblebee

**DOI:** 10.64898/2026.11.30.769522

**Authors:** Josefina Lohrmann, Eduardo Zattara, Marina Arbetman

## Abstract

Understanding what drives parasite seasonality within dominant invasive species is critical for predicting disease risk in recipient communities. In northwestern Patagonia, the invasive bumblebee *Bombus terrestris* now dominates pollinator assemblages across the region while harboring a diverse parasite community. Here, we investigated the temporal dynamics and ecological drivers of parasite prevalence in *B. terrestris* across three sites in northern Patagonia, Argentina. Using periodic PCR screening throughout the active season (312 individuals) and hierarchical Bayesian autoregressive models, we evaluated how infection probabilities for trypanosomatids, microsporidians, and neogregarines responded to host abundance, floral availability, temporal persistence, caste identity, and site-level variation. Overall, parasite prevalence was 79.8%, with 35.3% of individuals harboring co-infections, yet the three parasite groups exhibited divergent seasonal trajectories. Neogregarines showed low temporal persistence and increased with host density. Conversely, trypanosomatids and microsporidians exhibited moderate and high temporal persistence, respectively, and were decoupled from host or floral abundance. Caste identity further structured infection risk, with queens showing lower prevalence than workers for neogregarines and trypanosomatids, and males exhibiting elevated microsporidian prevalence. Moreover, seasonal caste phenology and composition diverged sharply among nearby sites, including an anomalously early and high male representation at one site and prolonged queen–worker codominance at another. Together, these results demonstrate that invasive *B. terrestris* acts as a seasonally structured parasite reservoir whose infection and demographic dynamics vary markedly among geographically close populations, showing that invasive hosts do not necessarily function as homogeneous epidemiological units across landscapes.

## Introduction

Invasive species that achieve rapid ecological dominance can disproportionately influence ecosystem processes, including the complex dynamics of infectious diseases. By establishing populations that amplify the circulation of shared native parasites (parasite spillback) or by introducing novel parasites to native hosts (parasite spillover), dominant invaders can transform disease dynamics at the community level (Colla et al., 2006; Kelly et al., 2009; Poulin et al., 2011; Stout & Morales, 2009). The global trade of bumblebees for crop pollination is a well-documented pathway for these processes, since large exotic populations can amplify both introduced and local parasites, increasing pathogen pressure on native communities (Graystock et al., 2013; Lohrmann et al., 2022; Velthuis & Doorn, 2006).

In South America, this dynamic is well illustrated by two European bumblebee species introduced to Chile: *Bombus ruderatus* in the early 1980s and *Bombus terrestris* in the late 1990s (Morales et al., 2013; Torretta et al., 2006). Both species subsequently spread across the Andes into Argentina, though their invasion histories differ markedly (Lohrmann et al., 2022). *B. ruderatus* was introduced once and remains confined to central-northern Patagonia. On the other hand, *B. terrestris* has been continuously imported for decades from different companies and varying sanitary conditions, and now is distributed throughout the entire Andean Patagonian region (Aizen et al., 2019; Smith-Ramírez et al., 2023). Several studies have shown that commercially reared bumblebee colonies frequently harbor parasite infections, making their repeated importation a recurrent pathway for parasite introduction, including the arrival of novel strains or genetic variants (Colla et al., 2006; Graystock et al., 2013; Smith-Ramírez et al., 2023; Trillo et al., 2019). Recurrent introductions have also favored the establishment of large and persistent *B. terrestris* populations across a wide geographic range.

Invasive populations in Patagonia currently harbor a diverse assemblage of microparasites, including the microsporidians *Vairimorpha bombi* and *Vairimorpha ceranae*, the trypanosomatids *Crithidia bombi* and *Lotmaria passim*, and the neogregarine *Apicystis bombi*, among others (Arbetman et al., 2013; Arismendi et al., 2021; Plischuk et al., 2017; R. Schmid-Hempel et al., 2014). Although the biogeographic origins of several of these parasites in the region remain under investigation, the superabundance of this invasive host across a broad geographic range, combined with the high interspecific transmission potential of these parasites, has created conditions for the amplification of parasite circulation (Plischuk & Lange, 2026). As a consequence, establishment of *B. terrestris* as the dominant bumblebee across Patagonia has reorganized the regional parasite landscape.

Parasite spread in bumblebee populations is mediated by transmission routes that operate at different scales. Most internal microparasites are transmitted via the fecal-oral route, with shared floral resources acting as transmission hubs that link foragers across colonies and species (Durrer & Schmid-Hempel, 1994; Figueroa et al., 2019; Graystock et al., 2015, 2020). In social organisms like *Bombus*, horizontal transmission within the colony occurs rapidly via contact between infected individuals, faeces and contaminated surfaces (Otterstatter & Thomson, 2006; Sah et al., 2021; P. Schmid-Hempel & Schmid-Hempel, 1993), establishing intra-colonial infection cycles that then feed back into the broader community. At the same time, the seasonal progression of the colony cycle shifts the dominant castes in the host population, from queens early in the season, to workers during colony growth, and to males and new queens toward the end of the cycle (Goulson, 2010). Because these castes differ in behavior and susceptibility, this turnover may contribute to temporal variation in exposure and transmission potential (Camenzind et al., 2025; Ruiz-González et al., 2022; Salvarrey et al., 2021; Votavová et al., 2022). Beyond host density, floral availability can modulate exposure to environmentally transmitted parasites by altering encounter rates on flowers. High floral abundance disperses infectious propagules across more floral units, diluting transmission risk per visit (Graystock et al., 2020), whereas spatially aggregated floral patches in resource-poor landscapes can concentrate foraging activity and increase opportunities for parasite deposition and acquisition (Cohen et al., 2022; Piot et al., 2019). Together, these intrinsic and extrinsic factors generate testable predictions about the temporal structure of infection dynamics.

Characterizing the seasonal dynamics of infection within this dominant host is therefore important for understanding its potential role as an epidemiological driver in the pollinator community. While existing studies have established that *B. terrestris* sustains high parasite prevalence in Patagonia, most rely on point-in-time sampling, leaving the temporal dynamics and ecological drivers of fluctuation largely understudied. Here, we address this gap by characterizing the seasonal prevalence of three groups of internal parasites-trypanosomatids, microsporidians, and neogregarines-in invasive *B. terrestris* populations across northern Patagonia. We evaluate how dominant-host abundance, floral abundance, temporal persistence, caste identity, and site-level variation relate to infection dynamics throughout the activity season. We asked whether seasonal variation in parasite prevalence was consistent with a density-dependent (mass-action) transmission process. Under this framework, we predicted that parasite prevalence would increase with *B. terrestris* abundance and decline with floral abundance, as a greater number of flowers may disperse bees and infectious propagules across the landscape (Graystock et al., 2020). We further predicted that workers would exhibit higher infection probabilities than queens or males, reflecting their intensive foraging activity and sustained exposure to environmental inoculum. Finally, we characterize spatial and temporal variation in caste phenology to contextualize caste-specific patterns of infection.

## Methods

### Study sites

Periodic samplings were conducted at three sites near San Carlos de Bariloche, Argentina, distributed along a 45 km west–east precipitation gradient within or adjacent to Nahuel Huapi National Park: Puerto Blest (PB), Llao Llao (LL) and Cerro Otto (CO). Annual rainfall decreases from approximately 3500 mm at PB to 2000 mm at LL and 1000 mm at CO (Chimner et al., 2011; Pereyra et al., 2009), resulting in marked differences in forest composition and structure across the study area (Kitzberger, 2012). PB is within a National Park characterized by native Valdivian temperate rainforest; LL is located within a suburban nature reserve dominated by native mixed forest of southern beeches (*Nothofagus dombeyi)* and cedars (*Austrocedrus chilensis*); and Cerro Otto is a peri-urban area dominated by cedar and lenga beech (*Nothofagus pumilio*) forest. At all three sites, anthropogenic disturbances have created open clearings that facilitate the establishment of exotic flowering plants, including scotch broom (*Cytisus scoparius*), sweetbriars (*Rosa rubiginosa*), clover (*Trifolium spp.*), blackberry (*Rubus ulmifolius)*, thistle (*Carduus thoermeri*), appletree (*Malus domestica)*, and cherry tree (*Prunus spp*).

### Bumblebee collections

Each site was surveyed every 10–15 days from late September to February during the 2022-2023 spring-summer season. During surveys, a minimum target of 10 *B. terrestris* individuals were captured by hand or using hand nets. Specimens were placed individually in vials and refrigerated until stored at -20°C in the laboratory for subsequent analyses. At Cerro Otto, very few individuals were found before mid-November, resulting in limited sampling of the spring queen emergence phase at this site.

### Flower and bumblebee abundance

During each sampling event, we surveyed eight 50-m transects to estimate the number of open flowers per plant species. Flowering species were mostly identified in the field, with some specimens later confirmed in the laboratory from collected vouchers. Inflorescences composed of small flowers (e.g., *Trifolium* sp., *Carduus* sp., *Cirsium* sp., *Taraxacum* sp.) were recorded as single floral units. The mean floral abundance per transect per sampling date was calculated and used as an explanatory variable in subsequent models. Simultaneously, we recorded the number of individuals observed for each of the three bumblebee species (two invasive and one native), which were readily distinguished in the field by their colour patterns. *Bombus terrestris* abundance was standardized using sampling hour as unit effort (*i.e.*, individuals per hour) and included as an explanatory variable in the models.

### Sample DNA extraction

To assess the presence of each parasite species, we randomly selected ∼ 10 individuals per sampling event for dissection, for a total of 312 bumblebees **(Figure S1).** Once caste was confirmed, individuals were dissected under a stereomicroscope. Between dissections, forceps were wiped clean with tissue paper, immersed in alcohol, and flame-sterilized for several seconds using a gas burner. Since target parasites may colonize extra-intestinal tissues (Lipa & Triggiani, 1996; Otti & Schmid-Hempel, 2007; Plischuk et al., 2015), all internal abdominal tissues-including the digestive tract, Malpighian tubules, tracheae, fat body, and reproductive system-were transferred to a tube containing 200 µL buffer to ensure comprehensive screening. DNA was extracted using the PuriPrep-T kit (Cat. No. K1208-50, Inbio Highway, Tandil, Buenos Aires, Argentina) following the manufacturer’s protocol, and amplified using taxon-specific primers (see below).

### Parasite screening by PCR

To estimate parasite prevalence, we screened bumblebees for trypanosomatids (CB-SSUrRNA-F2/CB18SR2), microsporidians (MSporF2/MSporDegR), and neogregarines (Apicyst357F/Apicyst357R) using the multiplex PCR panel described by Mullins et al. (2020). Primer sequences, target regions, expected amplicon sizes, and reported taxonomic coverage are provided in **Table S1**. Trypanosomatids reported to infect *Bombus* include *Crithidia bombi*, *Crithidia expoeki*, *Crithidia mellificae*, *Crithidia mexicana*, and *Lotmaria passim*. Reported microsporidians include *Vairimorpha ceranae*, *Vairimorpha apis*, *Vairimorpha bombi*, *Vairimorpha neumani*, and *Tubulinosema pampeana*. Regarding neogregarines, *Apicystis bombi* and *Apicystis cryptica* are the only two species known to infect bumblebees. Although *A. cryptica* had not been described when the primers were originally developed, it is expected to be amplified by the panel due to the broad-range specificity (Mullins et al., 2020, **Table S1**).

PCRs were performed in a final volume of 25 µL containing 1X reaction buffer, 1.5 mM MgCl, 0.4 mM of each dNTP, 0.4 µM of each primer, 2.5 U of DNA polymerase (Inbio Highway), and 2 µL of template DNA. PCR products were run alongside a size standard on a 2% agarose gel, stained with GelRed to visualise and estimate amplicon size. Each PCR run included a no-template negative control and a positive control with DNA from bumblebees carrying all three parasite groups. Ambiguous reactions were repeated. PCR products were confirmed by Sanger sequencing. Detection of parasite DNA indicates its presence but does not necessarily demonstrate active infection or clinical disease.

### Statistical analyses

#### Modeling parasite prevalence dynamics

To characterize seasonal changes in parasite prevalence in the invasive *B. terrestris* and evaluate their association with floral and host abundance and caste identity, we fitted separate hierarchical Bayesian models for each parasite group. The models included an autoregressive temporal structure to account for the dependence among consecutive sampling periods. We used data from 312 *B. terrestris* individuals screened for the three parasite groups, collected over the active season from Puerto Blest (126 individuals; 12 sampling dates), Llao Llao (103 individuals; 10 dates), and Cerro Otto (83 individuals; 8 dates) (**Figure S1**).

For each parasite group, the number of infected individuals at site *s*, time *t*, and caste *c*, *Y_s,t,c_* was modeled as:

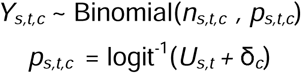

where n_s,t,c_ is the number of individuals screened and p_s,t,c_ is the infection probability. The term U_s,t_ represents the underlying infection state at each site and time. Caste was included through δ*_c_*, with workers as the reference caste and separate effects estimated for queens and males. Thus, all castes shared the same underlying temporal trend within each site, but their infection probabilities could differ relative to workers.

The latent infection state followed a first-order autoregressive process:

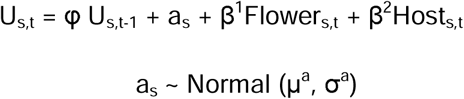

Here, φ measures temporal persistence in infection state between consecutive sampling events, and a_s_ captures site-level differences in the latent infection process. The covariate Flower represents log-transformed floral abundance, while Host represents *B. terrestris* abundance. Both covariates were centered and standardized across observed site-date combinations before model fitting. Missing covariate values for a sampling event were replaced by the corresponding site-specific mean.

We implemented the model in Stan via the *cmdstanr* interface in RStudio (v. 2024.4.1), using weakly informative priors for all parameters. We ran four independent Markov chain Monte Carlo (MCMC) chains for 3000 iterations each, discarding the first 1000 as warm-up. Chain convergence was assessed by ensuring that R was below 1.01 for all parameters. Posterior predictive checks were performed to assess model performance and goodness-of-fit. We simulated replicated data from the fitted model and examined the distribution of residuals using the DHARMa package (Hartig, 2016) **(Figure S2).**

#### Modeling seasonal dynamics of castes

To model changes in the caste composition of *B. terrestris* throughout the season and across different sites, we utilized a total of 772 individuals collected and identified by caste in the laboratory (Puerto Blest: n=355; Llao Llao: n=189; Cerro Otto: n=228) **(Figure S3)**. Data were analyzed using a Bayesian multinomial logistic regression model, where the observed caste *Y*_i_ for an individual *i* follows a categorical distribution with probabilities *p_ik_* for each category *k* (queens, workers, and males). These probabilities are linked to a linear predictor *n_ki_* via the softmax link function, ensuring that the probabilities for the three castes sum to one.

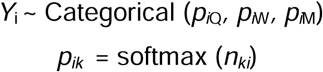

For the non-reference categories (queen and male), the linear predictor integrates spatial and temporal factors as follows:

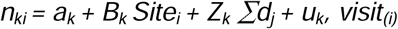

Here, *a_k_* and *B_k_* represent the intercept and the fixed effect of the site, respectively. To capture phenology, we modeled time using a monotonic effect (*Z_k_* ∑d*_j_*). Unlike linear models that assume a constant rate of change, this approach allows the speed of phenological transitions to vary across the season. Specifically, *Z_k_* estimates the total magnitude of the change, while the parameters *d_j_* distribute this total change across the sampling intervals. Although the monotonic time effect is identical across sites on the linear scale, the site effect (*B_k_*) introduces a baseline shift. When passed through the non-linear softmax link, these additive shifts generate distinct probability curves, capturing site-specific differences in caste timing and dominance. Finally, we included the term *u_k_, visit_(i)_* as a random intercept to control for the non-independence of individuals captured during the same sampling event.

The model was implemented using the *brms* package in RStudio (v. 2024.4.1), using flat priors for all parameters. We ran 4 Markov Chain Monte Carlo (MCMC) chains with 3000 iterations each discarding the first 1500 as warm-up. Chain convergence was assessed by ensuring that R was below 1.01 for all parameters. Validation via posterior predictive checks confirmed that the model adequately replicated the observed caste proportions across different sites and times (**Figure S4**).

## Results

### Bumblebee community

Across the three study sites, the invasive *B. terrestris* was the most abundant bumblebee throughout the sampling season (**Figure S5**). The only native species, *B. dahlbomii*, was recorded repeatedly at Puerto Blest, only occasionally at Llao Llao, and not at Cerro Otto. We therefore compared the abundance of *B. terrestris* and *B. dahlbomii* at Puerto Blest, where the native species was recorded recurrently. Across the season there, mean hourly abundance was 34.43 ± 26.29 individuals h ¹ for *B. terrestris* and 1.87 ± 0.72 individuals h ¹ for *B. dahlbomii*; thus, *B. terrestris* was approximately 18 times more abundant. The non-native *B. ruderatus* was rare, with only two individuals recorded at Puerto Blest during the season.

### Parasite prevalence

Of the 312 *Bombus terrestris* individuals screened, only 20.2% (n = 63) tested negative for all three parasite groups. Detection of a single group was the most common result (44.6%; n = 139), while 35.3% (n = 110) of individuals tested positive for multiple parasite groups: 31.4% (n = 98) for two and 3.8% (n = 12) for all three. Trypanosomatids (51.0%) and neogregarines (48.4%) were the dominant groups, followed by microsporidians (19.6%) (Figure 1). Observed prevalence patterns varied across castes and sampling sites. Queens showed lower observed prevalence than workers and males for trypanosomatids and neogregarines; males showed higher prevalence than workers and queens for microsporidians. Spatial patterns also differed among parasite groups.

Trypanosomatids were most prevalent at Llao Llao (64.1%) and Cerro Otto (57.8%), with lower prevalence at Puerto Blest (35.7%). Neogregarines showed a narrower range across sites (45.2 - 53.4%), reaching their highest observed prevalence at Llao Llao. Microsporidians showed the largest spatial contrast, with prevalence highest at Cerro Otto (42.2%), intermediate at Llao Llao (18.4%), and lowest at Puerto Blest (5.6%).

**Figure 1.**
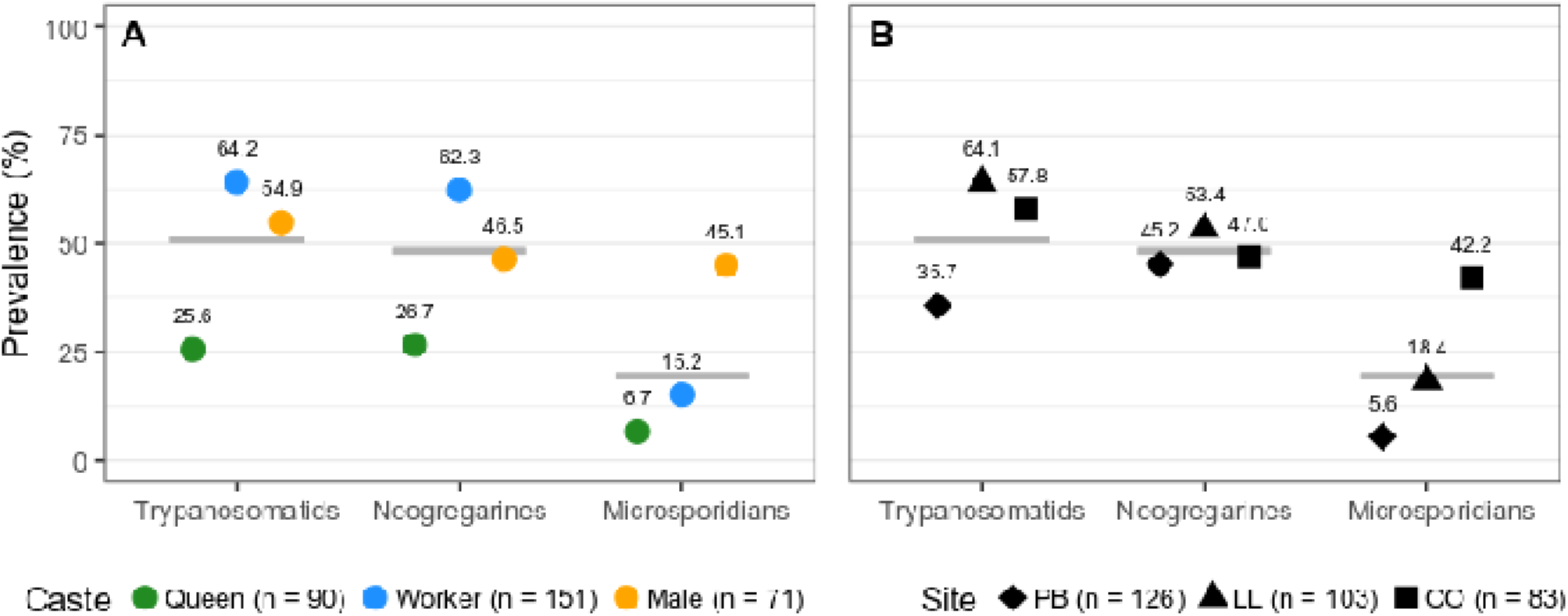
Prevalence of trypanosomatids, neogregarines and microsporidians in *B. terrestris* separated by caste (all sampling sites merged) (A) and sampling site (all castes merged) (B). Points represent the prevalence (%) for each specific group. The solid grey horizontal lines indicate the overall mean prevalence for each parasite across all samples. Sample prevalences are shown next to each data point. PB = Puerto Blest, LL = Llao Llao, CO = Cerro Otto.

### Temporal trends of parasite prevalence in the invasive populations

Temporal patterns of parasite prevalence differed clearly among parasite groups (**Figure 2**), reflecting differences in temporal persistence, spatial heterogeneity, and associations with host abundance and caste identity. Floral abundance, in contrast, showed no clear effect in any model. Full model estimates are provided in the **Supplementary Material, Table S2**. Here, we report the main effects as odds ratios.

Trypanosomatids exhibited moderate temporal persistence between consecutive sampling events (φ = 0.63; CI_95%_ = 0.39, 0.86). The odds of infection were not associated with floral abundance (OR = 1.16; CI_95%_= 0.87, 1.57) or *B. terrestris* abundance (OR = 0.82; CI_95%_ = 0.63, 1.07), although the latter showed a weak negative tendency. Queens were less likely to be infected than workers, with about 58% lower odds of infection (OR_Q-W_ = 0.42; CI_95%_= 0.18, 0.95). Males showed no clear difference from workers (OR_M-W_ = 0.63; CI_95%_ = 0.32, 1.24).

Neogregarines showed low temporal autocorrelation (φ = 0.25; CI_95%_ = 0.05, 0.53), indicating weaker dependence on previous infection levels. In contrast to the previous model, prevalence had a positive association with *B. terrestris* abundance: each 1-SD increase in host abundance was associated with 1.33-fold higher odds of infection (OR = 1.33; CI_95%_ = 1.02, 1.74), while floral abundance had no effect (OR = 0.99; CI_95%_ = 0.75, 1.29). Caste effects were particularly strong: queens had approximately 79% lower odds of infection than workers (OR_Q-W_ = 0.21; CI_95%_ = 0.10, 0.43). Males showed a similar but less certain tendency, with 47% lower odds than workers and a credible interval that slightly overlapped 1 (OR_M-W_ = 0.53; CI_95%_ = 0.28, 1.02).

Finally, microsporidian prevalence showed the strongest temporal inertia, with levels in each sampling period closely linked to those in the preceding one (φ = 0.83; CI_95%_ = 0.63, 0.96). Neither floral abundance nor *B. terrestris* abundance showed a clear association with prevalence (OR = 1.05, CI_95%_ = 0.77, 1.45; and OR = 0.97, CI_95%_ = 0.69, 1.35, respectively). Queens showed no clear difference from workers (OR_Q-W_ = 0.75; CI_95%_ = 0.20, 2.53), whereas males had more than twice the odds of infection observed in workers (OR_M-W_ = 2.33; CI_95%_ = 1.08, 4.93).

**Figure 2.**
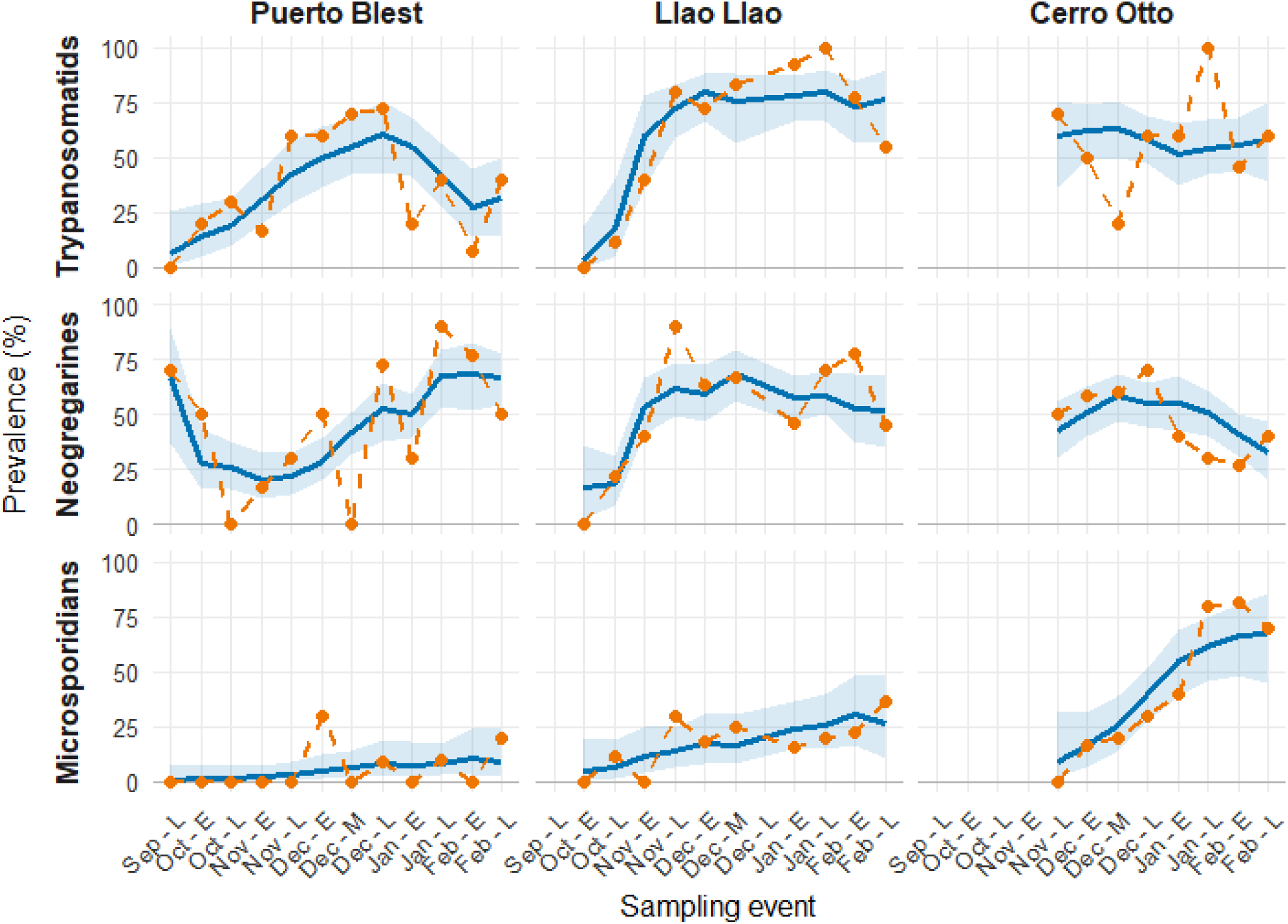
Seasonal parasite dynamics in *B. terrestris* populations of Northern Patagonia. Rows correspond to the dynamics for trypanosomatids, neogregarines, and microsporidians, while columns correspond to sampling sites: Puerto Blest, Llao Llao, and Cerro Otto. Orange points and dashed lines show the raw observed prevalence per visit. X-axis labels indicate the month and specific sampling event; E, M, and L indicate early, middle, and late in the month, respectively. The blue trend lines represent the median predicted probability of infection, and the shaded regions indicate the 95% credible intervals.

### Spatial and temporal variation in caste composition in invasive populations

#### Spatial variation

The multinomial model showed differences in caste composition among the three sites when averaged across the sampling season (**Table 1**). Workers predominated at Llao Llao (61.0%), followed by queens (28.3%) and males (10.7%). Puerto Blest showed similar probabilities for workers (48.8%) and queens (46.8%), with relatively few males (4.3%). Queen probability was 18.5 percentage points higher at Puerto Blest than at Llao Llao (CI_95%_ = 2.2, 39.3), although the difference from Cerro Otto remained uncertain. Cerro Otto had the highest probability of males (38.2%), exceeding Puerto Blest by 33.9 percentage points (CI_95%_ = 19.6, 48.8) and Llao Llao by 27.5 percentage points (CI_95%_ = 11.3, 44.1). It also had the lowest estimated probability of workers (24.4%).

**Table 1.** Estimated probability of *Bombus terrestris* caste occurrence across sampling sites. Values represent the mean estimate and 95% credible intervals.

| **Site** | **Caste** | **Mean probability (%)** | **CI<sub>95</sub><br>(lower-upper)** |
|---|---|---|---|
| Puerto Blest | Queen | 46.8 | 34.3 - 62.9 |
|  | Worker | 48.8 | 32.7 - 62.2 |
|  | Male | 4.3 | 0.9 - 10.3 |
| Llao Llao | Queen | 28.3 | 15.5 - 39.9 |
|  | Worker | 61.0 | 46.3 - 75.3 |
|  | Male | 10.7 | 3.3 - 21.1 |
| Cerro Otto | Queen | 37.4 | 24.9 - 50.6 |
|  | Worker | 24.4 | 12.2 - 39.7 |
|  | Male | 38.2 | 24.9 - 52.1 |

#### Temporal variation

To characterize the shape and magnitude of seasonal caste turnover, we fitted a multinomial model with a monotonic effect of time shared across sites. The earliest captures consisted exclusively of queens, recorded in late September at Puerto Blest and early October at Llao Llao and Cerro Otto (with few early-season captures at Cerro Otto; **Figure S3**). The fitted curves showed a sharp decline in queen representation during late spring as workers increased. Queen dominance persisted longer at Puerto Blest, where workers became the most probable caste in early December, compared with early November at Llao Llao (**Figure 3**). Males were first recorded in late November at Cerro Otto, early December at Llao Llao, and late December at Puerto Blest (**Figure S3**). In the fitted curves, male representation increased progressively through the season. Males became the most probable caste at Cerro Otto in late December and remained so until the final sampling event. At Llao Llao and Puerto Blest, workers retained the highest probabilities through February (**Figure 3**).

**Figure 3.**
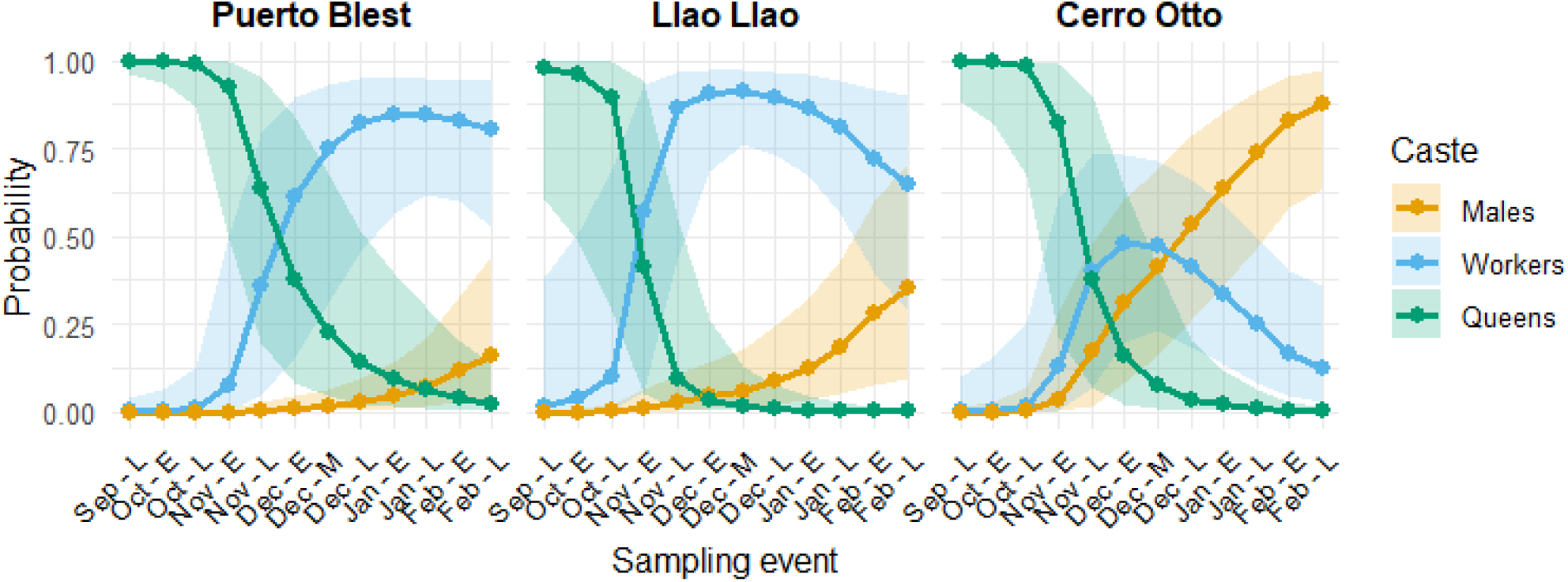
Seasonal dynamics of caste composition. Predicted probability of occurrence for each caste (queen, worker, male) throughout the sampling season at the three study sites (Puerto Blest, Llao Llao, Cerro Otto). X-axis labels indicate the month and specific sampling event; E, M, and L indicate early, middle, and late in the month, respectively. Points represent the posterior median and the shaded regions indicate the 95% credible intervals.

### Discussion

By tracking seasonal parasite prevalence alongside caste composition and phenology across three populations in northwestern Patagonia, we show that co-occurring parasite groups within invasive *Bombus terrestris* follow divergent seasonal trajectories (**Figure 2**). Neogregarine prevalence was positively associated with seasonal variation in host abundance, whereas trypanosomatids and microsporidians showed greater temporal inertia between consecutive sampling events. Caste identity was also associated with prevalence, so the marked differences in caste proportions and phenology among sites help interpret spatial and temporal variation in infection. Floral abundance, however, showed no detectable association with prevalence, suggesting that total flower availability at the site-date scale may not capture the floral conditions most relevant to transmission.

*Bombus terrestris* strongly dominated the bumblebee assemblage at all three sites. The earlier invader, *B. ruderatus*, was rare, and although the native *B. dahlbomii* historically occupied all sampled sites prior to invasions (Morales et al., 2013; Morales & Aizen, 2002), it was recorded mainly at Puerto Blest. This current distribution likely reflects its association with cold, humid climates and forest habitats such as the Valdivian temperate rainforest (Morales et al., 2022). Even there, *B. terrestris* was approximately 18 times more abundant than the native species (**Figure S5**). Its high abundance, combined with frequent parasite detection, suggests that it could contribute substantially to the pool of parasite-carrying foragers using floral resources shared with other bees. Seasonal changes in its parasite prevalence and caste composition may therefore have consequences beyond this host, given the potential influence of dominant hosts on community-wide parasite dynamics (Graystock et al., 2020).

Neogregarines showed the lowest temporal autocorrelation (φ = 0.25) and were positively associated with host abundance, a pattern compatible with increased horizontal transmission at higher host densities. During the period of maximum *B. terrestris* activity, higher forager densities and repeated use of shared resources may increase the probability that susceptible individuals encounter environmental inocula. The lower prevalence observed in queens is consistent with this mechanism: queens are sampled during nest founding, before the *Bombus* population reaches peak density, and represent individuals that have already survived overwintering, factors that act together to reduce observed prevalence in this caste (Orlova et al., 2023). Since vertical transmission or infection of immature stages has not been documented (Anderson, 2020; Graystock et al., 2016; Plischuk & Lange, 2024), these patterns suggest that horizontal transmission among adults may be an important driver of neogregarine amplification in the field. In contrast, trypanosomatids (φ = 0.63) and microsporidians (φ = 0.83) showed higher temporal autocorrelation, indicating that prevalence in each sampling period was closely related to prevalence in the previous one. Because this temporal structure was not strongly linked to host abundance or floral abundance, it may instead reflect processes that keep infections circulating within colonies. In social insects like *Bombus*, the continuous overlap of generations makes horizontal transmission between nestmates functionally equivalent to vertical transmission (Imhoof & Schmid-Hempel, 1999).Thus, even parasites that are not transmitted through eggs, such as bee-infecting trypanosomatids like *Crithidia* spp. (Arismendi et al., 2022; Schmid-Hempel et al., 2019), may persist at the colony level through the continual exposure of new cohorts to parasites already present in the nest (Parsche & Lattorff, 2018), potentially driving the stable temporal patterns observed in our study. As in neogregarines, the lower prevalence of trypanosomatids in queens may reflect reduced exposure during solitary nest founding, selective loss of infected individuals during overwintering, or reduced susceptibility of gynes to infections such as *C. bombi* (Orlova et al., 2023; Ruiz-González et al., 2022). Together, these patterns suggest that colony level processes help maintain trypanosomatid prevalence over time, while caste specific exposure or susceptibility may keep infection lower in queens.

For microsporidians, larval infection likely provides an additional stabilizing pathway. In the genus *Vairimorpha*, larval infection is more frequent than adult-to-adult transmission and results in individuals emerging already harboring high parasite loads (Dunn et al., 2001; Rutrecht & Brown, 2008) providing a possible mechanism for persistence across time. Beyond colony-level dynamics, site-level differences also suggest a possible role of external reservoirs. Microsporidian prevalence was higher at Cerro Otto, a peri-urban site with high *Apis mellifera* density, than at Puerto Blest, a protected area where managed honeybees are absent (Manrique et al. unpub.). This pattern is consistent with a possible contribution of managed honeybees to parasite circulation, although our observational data cannot test this mechanism.

Microsporidian prevalence was also higher in males than in queens or workers. However, this association appeared to be influenced by the Cerro Otto population, which combined the highest prevalence levels with an unusually high abundance of males. At least two explanations could account for this association. One possibility is that males are intrinsically more susceptible to infection (Camenzind et al., 2025; Huth-Schwarz et al., 2012). Another is that their late production in the colony cycle increases exposure to parasites that have accumulated throughout the season. Because Cerro Otto contributed strongly to this result, we interpret this pattern cautiously, as it may reflect local demographic conditions rather than a caste-specific effect.

Given that caste identity emerged as an important predictor of parasite prevalence, understanding how caste composition varied among sites may also help explain some of the observed spatial patterns. Phenological patterns of caste composition exhibited significant spatial variation, suggesting that *B. terrestris* colonies may adopt different developmental strategies or experience varying levels of success over short geographical distances. At Llao Llao, caste composition followed the expected colony cycle for *B. terrestris*, with queens dominating early in the season, workers becoming the main caste during colony growth, and males increasing toward the end of the activity period. This pattern is consistent with successful colony establishment and progression toward the reproductive phase of the colony cycle. In contrast, in Puerto Blest, queens remained predominant for longer before being replaced by workers, and males were less represented over the season (**Figure 3**). Because mature *B. terrestris* colonies typically produce many workers from a single founding queen, this pattern may indicate reduced colony establishment success, delayed colony development, or smaller colony sizes at this site. Across all sites, gynes were rarely encountered, and the queen category therefore consisted predominantly of overwintered foundresses rather than newly produced reproductive females.

Cerro Otto showed a different pattern characterized by an early and unusually high proportion of males. One possible explanation is variation in colony developmental strategy, with a higher contribution of early-switching colonies that invest in males sooner and produce fewer workers (Duchateau & Velthuis, 1988). Another, non-exclusive possibility is that local environmental conditions or parasite pressure influenced colony development and reproductive output.

Experimental evidence supports this possibility, as *V. bombi* infection has been shown to increase male production in *Bombus* colonies (Imhoof & Schmid-Hempel, 1999). A third possibility is that some of the early males at Cerro Otto were diploid males. In *Bombus*, diploid males can arise when queens mate with males that share the same sex-determining allele, a situation that could occur locally if introduced populations have limited genetic variation at this locus (Duchateau et al., 1994; Leung et al., 2026). Because diploid males develop from fertilized eggs that would otherwise become females, they may appear during the worker-production phase rather than only at the end of the colony cycle (Whitehorn et al., 2009). However, given that caste composition, site identity, and seasonal timing are naturally correlated in our dataset, the mechanisms underlying the elevated male abundance observed at Cerro Otto remain unresolved.

Finally, floral abundance did not show a detectable association with prevalence for any parasite group. This lack of association does not mean that flowers are unimportant for transmission. Rather, the scale at which floral abundance was measured may not have captured the floral conditions most relevant to transmission. For trypanosomatids and microsporidians, within-colony transmission or other colony-level persistence mechanisms may dominate seasonal prevalence patterns, reducing the apparent influence of flower availability at the site-date scale. Alternatively, transmission through flowers may depend more on visit rates, floral species identity, or contamination per flower than on total floral abundance (Figueroa et al., 2019; Graystock et al., 2015). Floral dilution effects may be more evident at the community level, where multiple bee species share floral resources, than within a single dominant invasive host (Graystock et al., 2020). Testing these alternatives will require experimental manipulation of floral resources, multi-host sampling, and parasite strain-level identification.

## Conclusion

Invasive *Bombus terrestris* populations in northern Patagonia maintained high prevalence of multiple internal parasite groups throughout the activity season, but these parasites did not share a single seasonal pattern. Trypanosomatids and microsporidians showed stronger temporal persistence, suggesting that once established within local populations, they may be maintained by processes operating within colonies or alternative hosts. In contrast, neogregarines were more closely associated with host abundance, consistent with seasonal amplification as bumblebee densities increase. Caste identity further structured infection patterns, with queens generally showing lower prevalence than workers and males showing elevated microsporidian prevalence.

These caste-associated differences emphasize that seasonal changes in parasite prevalence cannot be interpreted independently of colony phenology. This makes strong spatial variations in caste composition and phenology particularly relevant, and suggest that *B. terrestris* does not behave as a homogeneous epidemiological unit across the landscape. Summarizing, these findings identify invasive *B. terrestris* as an abundant, persistent and seasonally structured reservoir of multiple parasite groups in Patagonia. Although our data do not directly measure spillover to native pollinators, this study identifies when, where, and in which host castes parasite pressure is most likely to accumulate, providing a baseline for future multi-host studies of parasite transmission among invasive bumblebees and native pollinator communities.

## Contributions

Josefina Lohrmann: conceptualization, data curation, formal analysis, investigation, methodology, project administration, software, validation, visualization, writing - original draft preparation, writing - review & editing. Marina Arbetman: conceptualization, funding acquisition, methodology, project administration, resources, supervision, writing - review & editing. Eduardo Zattara: conceptualization, funding acquisition, project administration, resources, supervision, writing - review & editing.

## Acknowledgment

This research was supported by the National Geographic Society (Grant No. NGS-97579C-22) and the Consejo Nacional de Investigaciones Científicas y Técnicas (CONICET, Argentina). We thank Agostina Torres, Oriana Manrique, Aimé Iglesias, and Victoria Campopiano for their valuable assistance during fieldwork. We are grateful to Juan Gurevitz and Lican Martínez for their help with model formulation and insightful advice on the statistical analyses, and to Mark Brown for stimulating discussions and thoughtful feedback that enriched our interpretation of parasite dynamics. Finally, we thank the Municipalidad de San Carlos de Bariloche and the Administración de Parques Nacionales (APN) for authorizing the study in Parque Municipal Llao Llao and Parque Nacional Nahuel Huapi, respectively, as well as the APN and the Universidad Nacional del Comahue for providing access to the Puerto Blest Biological Station facilities, which made sampling in this remote area possible.

## Data Availability Statement

All raw datasets and R/Stan scripts used for the statistical analyses are publicly available on Zenodo (Lohrmann et al., 2026). Newly generated parasite sequences have been deposited in GenBank under accession numbers QB375896-QB375898 (trypanosomatids), QB375910-QB375912 (neogregarines), and QB375946-QB375947 (microsporidia).

