## Supplementary_material for "Infection persistence, caste turnover, and host density shape divergent parasite seasonality in an invasive bumblebee"

##### **Table S1.** Primer sequences, target regions, and expected amplicon sizes for the multiplex PCR panel used in this study (Mullins et al., 2020). Taxonomic coverage and previous experimental testing are summarized from the original studies. The trypanosomatid forward and reverse primers were described by Schmid-Hempel & Tognazzo (2010) and Tripodi et al. (2018), respectively. This pair is predicted to amplify members of *Blastocrithidia*, *Blechomonas*, *Crithidia*, *Lotmaria*, *Herpetomonas*, *Lafontella*, *Leptomonas*, *Novymonas*, *Paratrypanosoma*, *Sergeia*, *Wallaceina*, and *Zelonia* (Trypanosomatidae); Tripodi et al. (2018) experimentally tested it in the four species listed in the table. Mullins et al. (2020) developed the neogregarine and microsporidian pairs. The neogregarine pair was designed to detect *Apicystis bombi*, with additional amplification predicted for an unidentified neogregarine from *Euscepes postfasciatus* (370 bp). An *in silico* comparison performed here identified exact matches for both primers in a transcript assigned to *A. cryptica* (GHFY01001509.1; Schoonvaere et al. (2020)), predicting a 369-bp amplicon. For microsporidians, Mullins et al. (2020) confirmed *Vairimorpha bombi* and *V. ceranae* by amplicon sequencing; expected sizes for the remaining species were predicted from sequence data.

| **Parasite group** | **Primer pair (F/R)** | **Sequence (5′–3′)** | **Target region** | **Species** | **Amplicon**  **size (bp)** |
| --- | --- | --- | --- | --- | --- |
| **Trypanosomatids** | CB-SSUrRNA-F2  CB18SR2 | CTTTTGACGAACAACTGCCCTATC  TGCTCCTTTGTTATCCCATGCT |  | *Crithidia bombi* | 584 |
|  |  |  | 18S rRNA | *Crithidia expoeki* |  |
|  |  |  |  | *Crithidia mellificae* |  |
|  |  |  |  | *Lotmaria passim* |  |
| **Neogregarines** | Apicyst357F  Apicyst357R | AGCGATGGATGTCTTGGGTC  CCTAGTTAGTTTCTTTTCCTCCGC | 5.8S–ITS2–28S rRNA | *Apicystis bombi* | 357 |
| **Microsporidia** | MSporF2  MSporDegR | AGTGGTGCATGGCCGTTTTC  GGTGTGTRCAAAGAACAGGG |  | *Vairimorpha apis* | 271 |
|  |  |  |  | *Vairimorpha neumani* |  |
|  |  |  | 16S rRNA | *Vairimorpha bombi* | 274 |
|  |  |  |  | *Vairimorpha ceranae* | 280-281 |
|  |  |  |  | *Tubulinosema pampeana* | 316 |

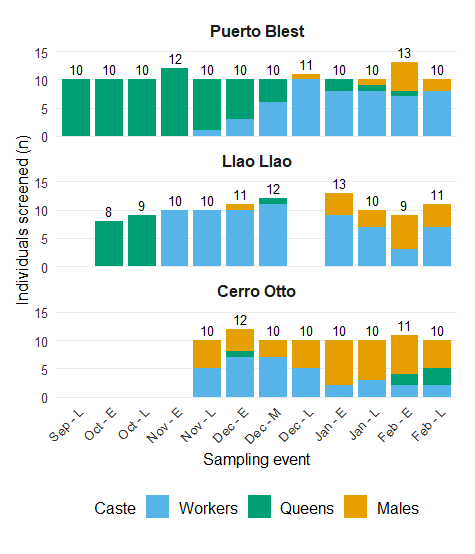

**Figure S1**. Number of *B. terrestris* individuals screened by caste, site, and sampling event. Numbers above bars give the total screened in each site-event. E, M, and L indicate early, middle, and late in the month, respectively.

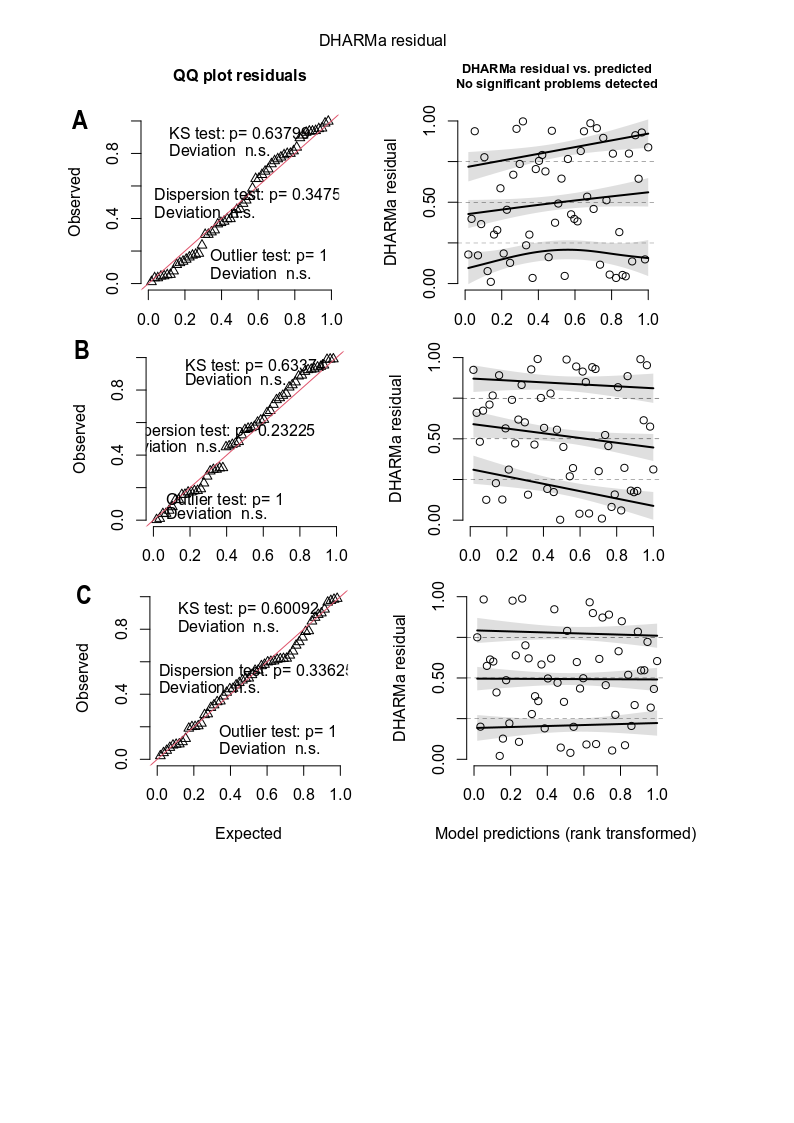

##### **Figure S2:** DHARMa residual diagnostics for the temporal pathogen-prevalence models of (A) Trypanosomatids, (B) Neogregarines, and (C) Microsporidians. Left panels show quantile–quantile plots of the scaled residuals, with tests for uniformity (Kolmogorov–Smirnov), dispersion, and outliers. Right panels show scaled residuals against rank-transformed model predictions. None of the diagnostic tests indicated significant deviations.

##### **Table S2.** Factors shaping the seasonal prevalence of three pathogen groups in *Bombus terrestris* populations from NW Patagonia. The table reports posterior medians, standard deviations (SD), and 95% credible interval limits (Q_2.5_ and Q_97.5_) on the original parameter scales. For caste and abundance effects, posterior median odds ratios (OR) and their 95% credible interval limits are also presented. Pr>0 and Pr<0 indicate the posterior probabilities that the parameter on its original scale is greater or less than zero, respectively. Rhat is the potential scale reduction factor, and ESSbulk is the bulk effective sample size. Parameter definitions: μ_a_, population mean of site-level baseline intercepts on the logit scale; σ_a_, among-site standard deviation of these intercepts; φ, first-order temporal autocorrelation; a_PB_, a_LL_, and a_CO_, are the site-specific intercepts for Puerto Blest, Llao Llao, and Cerro Otto, respectively, estimated hierarchically around μ_a_; B^1^, effect of standardized log floral abundance; B^2^, effect of standardized *B. terrestris* abundance; B_Q–W_, queen effect relative to workers; and B_M–W_, male effect relative to workers.

| **parasite** | **variable** | **median** | **sd** | **Q_2.5_** | **Q_97.5_** | **Pr>0** | **Pr<0** | **OR median** | **OR Q_2.5_** | **OR Q_97.5_** | **rhat** | **ess_bulk** |
| --- | --- | --- | --- | --- | --- | --- | --- | --- | --- | --- | --- | --- |
| Trypanosomatids | μ^a^ | 0.32 | 0.37 | -0.47 | 1.11 | 0.86 | 0.14 | — | — | — | 1.00 | 3303 |
|  | σ^a^ | 0.45 | 0.35 | 0.10 | 1.45 | 1.00 | 0.00 | — | — | — | 1.00 | 2509 |
|  | φ | **0.63** | 0.12 | 0.39 | 0.86 | 1.00 | 0.00 | — | — | — | 1.00 | 2948 |
|  | a_PB_ | 0.03 | 0.15 | -0.23 | 0.38 | 0.57 | 0.43 | — | — | — | 1.00 | 3563 |
|  | a_LL_ | 0.62 | 0.15 | 0.33 | 0.93 | 1.00 | 0.00 | — | — | — | 1.00 | 5712 |
|  | a_CO_ | 0.33 | 0.14 | 0.08 | 0.64 | 0.99 | 0.01 | — | — | — | 1.00 | 6773 |
|  | B^1^ | 0.15 | 0.15 | -0.14 | 0.45 | 0.84 | 0.16 | 1.16 | 0.87 | 1.57 | 1.00 | 3766 |
|  | B^2^ | -0.20 | 0.14 | -0.46 | 0.07 | 0.07 | 0.93 | 0.82 | 0.63 | 1.07 | 1.00 | 4286 |
|  | B_Q-W_ | **-0.88** | 0.42 | -1.70 | -0.05 | 0.02 | 0.98 | **0.42** | 0.18 | 0.95 | 1.00 | 6187 |
|  | B_M-W_ | -0.46 | 0.35 | -1.15 | 0.22 | 0.09 | 0.91 | 0.63 | 0.32 | 1.24 | 1.00 | 8653 |
| Neogregarines | μ^a^ | 0.30 | 0.29 | -0.36 | 0.85 | 0.89 | 0.11 | — | — | — | 1.00 | 2974 |
|  | σ^a^ | 0.24 | 0.31 | 0.01 | 1.20 | 1.00 | 0.00 | — | — | — | 1.00 | 2517 |
|  | φ | **0.25** | 0.13 | 0.05 | 0.53 | 1.00 | 0.00 | — | — | — | 1.00 | 4465 |
|  | a_PB_ | 0.25 | 0.19 | -0.11 | 0.63 | 0.92 | 0.08 | — | — | — | 1.00 | 6448 |
|  | a_LL_ | 0.42 | 0.17 | 0.11 | 0.77 | 1.00 | 0.00 | — | — | — | 1.00 | 7630 |
|  | a_CO_ | 0.22 | 0.20 | -0.18 | 0.60 | 0.87 | 0.14 | — | — | — | 1.00 | 5634 |
|  | B^1^ | -0.01 | 0.14 | -0.29 | 0.25 | 0.47 | 0.53 | 0.99 | 0.75 | 1.29 | 1.00 | 6307 |
|  | B^2^ | **0.28** | 0.14 | 0.02 | 0.56 | 0.98 | 0.02 | **1.33** | 1.02 | 1.74 | 1.00 | 6265 |
|  | B_Q-W_ | **-1.54** | 0.37 | -2.30 | -0.85 | 0.00 | 1.00 | **0.21** | 0.10 | 0.43 | 1.00 | 7091 |
|  | B_M-W_ | -0.63 | 0.33 | -1.26 | 0.02 | 0.03 | 0.97 | 0.53 | 0.28 | 1.02 | 1.00 | 7709 |
| Microsporidians | μ^a^ | -0.07 | 0.44 | -1.02 | 0.77 | 0.42 | 0.58 | — | — | — | 1.00 | 2643 |
|  | σ^a^ | 0.51 | 0.37 | 0.16 | 1.56 | 1.00 | 0.00 | — | — | — | 1.00 | 3287 |
|  | φ | **0.83** | 0.10 | 0.63 | 0.96 | 1.00 | 0.00 | — | — | — | 1.00 | 2651 |
|  | a_PB_ | -0.34 | 0.30 | -0.98 | 0.09 | 0.06 | 0.94 | — | — | — | 1.00 | 2910 |
|  | a_LL_ | -0.16 | 0.23 | -0.65 | 0.18 | 0.19 | 0.81 | — | — | — | 1.00 | 2947 |
|  | a_CO_ | 0.32 | 0.22 | -0.18 | 0.67 | 0.93 | 0.07 | — | — | — | 1.00 | 3308 |
|  | B^1^ | 0.05 | 0.16 | -0.27 | 0.37 | 0.63 | 0.37 | 1.05 | 0.77 | 1.45 | 1.00 | 4087 |
|  | B^2^ | -0.03 | 0.17 | -0.36 | 0.30 | 0.41 | 0.59 | 0.97 | 0.69 | 1.35 | 1.00 | 7484 |
|  | B_Q-W_ | -0.29 | 0.64 | -1.60 | 0.93 | 0.33 | 0.67 | 0.75 | 0.20 | 2.53 | 1.00 | 6457 |
|  | B_M-W_ | **0.85** | 0.39 | 0.08 | 1.59 | 0.98 | 0.02 | **2.33** | 1.08 | 4.93 | 1.00 | 7772 |

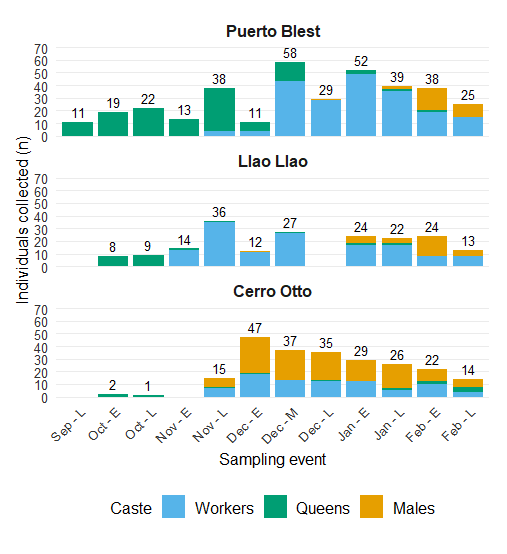

##### **Figure S3:** *Bombus terrestris* individuals included in the caste-phenology model, by caste, sampling event, and site. Stacked bars show the numbers of workers, queens, and males collected at each event and labels above the bars indicate the total number of individuals.

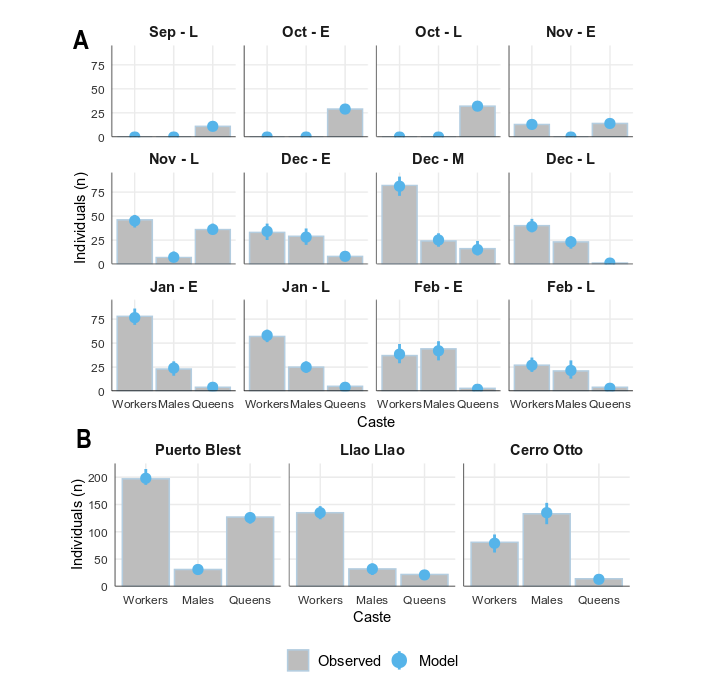

##### **Figure S4.** Posterior predictive checks of the caste composition model for *Bombus terrestris*. (A) Counts by caste and sampling event. (B) Counts by caste and study site. Grey bars show observed counts, blue points show the median counts from simulated datasets, and vertical lines indicate 90% posterior predictive intervals.

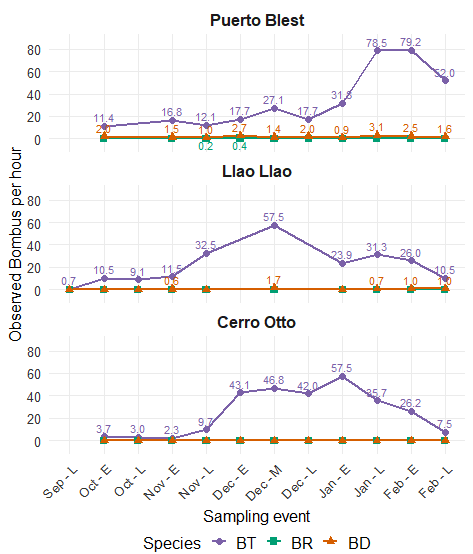

##### **Figure S5.** Observed hourly abundance of *Bombus terrestris* (BT), *B. ruderatus* (BR) and *B. dahlbomii* (BD), across sampling events at Puerto Blest, Llao Llao, and Cerro Otto. Points indicate observations, and numerical labels show abundance (individuals h⁻¹) only for non-zero values.
